# triMGE: multiclass prediction of mobile genetic elements and phage-plasmid subtyping

**DOI:** 10.64898/2026.12.18.775205

**Authors:** Md. Karim Uddin, Tommi Vatanen

## Abstract

Phage-plasmids combine properties of bacteriophages and plasmids, but several sequence classifiers do not distinguish them as a separate class. We developed triMGE, a classifier that predicts phages, plasmids, and phage-plasmids as three separate classes from nucleotide composition alone, without gene calling at prediction time, and that assigns a catalogue subtype to sequences identified as phage-plasmids. On a balanced benchmark of 4,248 sequences, a support vector machine using 5-mer frequencies achieved 91.4% accuracy and 91.4% macro F1 on 638 held-out sequences and 90.8% accuracy in five-fold cross-validation. A random forest combining 5-mers and HyenaDNA embeddings reached 92.3% test accuracy, but its mean cross-validation accuracy was 90.2%. geNomad and PPR-Meta lack a dedicated phage-plasmid label. The profile-based tool tyPPing assigned a type to 599 of 1,416 phage-plasmids (42.3%); this is a measure of coverage, not subtype accuracy. Among 268 held-out sequences already known to be phage-plasmids, the 5-mer model correctly assigned 247 to one of 15 catalogue-derived categories (92.2% accuracy; 92.8% macro F1). In relatedness-aware splits that retained all three classes and all 15 subtype categories in their respective tests, accuracy was 85.8% for three-class prediction and 69.3% for subtype assignment. These results show that short k-mer frequencies can distinguish the three curated classes, but accurate subtype assignment is more sensitive to how related sequences are partitioned. triMGE is available at https://github.com/mdkarimuddin/triMGE-cpu.

**Author summary:** Phage-plasmids combine features of temperate phages and plasmids, and some can transfer antimicrobial resistance genes. Sequence classifiers such as geNomad and PPR-Meta do not have a dedicated label for these elements. We tested whether counts of short DNA words could distinguish phages, phage-plasmids, and plasmids without gene calling. In a separate test on known phage-plasmids, we used the same features to assign subtypes. A subtype is a broad catalogue name such as P1 or N15, or a residual category for the remaining elements.

We assembled a balanced benchmark of 4,248 curated sequences. On held-out sequences, models using five-letter DNA words classified the three types at 91.4% accuracy and correctly assigned a subtype to 247 of 268 sequences already known to be phage-plasmids (92.2%). When we kept related genomes together rather than dividing them between training and test sets, accuracy was lower, especially for subtyping. A model that also used features from the DNA language model HyenaDNA scored slightly higher on the original three-class test set, but not in cross-validation. triMGE packages the two prediction steps without requiring gene calling; we measured their accuracy separately.

## Introduction

Mobile genetic elements (MGEs), including bacteriophages, plasmids, and phage-plasmids, contribute to horizontal gene transfer and can disseminate antimicrobial resistance and virulence genes [1,2]. Accurate computational classification of MGEs is therefore critical for metagenomic interpretation, plasmid epidemiology, and viral discovery. In addition, the way viral sequences are identified can influence which organisms and elements are reported in untargeted virome and mobilome analyses [3].

Phage-plasmids add another difficulty because they combine properties of phages and plasmids. Antibiotic resistance transfer has been demonstrated for a P1-like phage-plasmid through infection followed by lysogenic conversion [4]. P1 and N15 illustrate two forms of plasmid-like maintenance in phage-plasmids. During lysogeny, P1 is maintained as a low-copy circular plasmid [5]. In P1, the phd-doc toxin-antitoxin system stabilizes this state by eliminating cells that lose the prophage [6]. The N15 prophage is maintained as a linear plasmid with covalently closed hairpin ends [7]. Pfeifer et al. then surveyed bacterial genomes and described phage-plasmids as their own group of mobile elements [8]. These elements keep the genes needed to produce a phage particle and carry plasmid genes for replication and partitioning. In that filtered RefSeq survey, they accounted for about 5% of entries catalogued as phages and 7% of entries catalogued as plasmids [8]. Many fell into small or loose groups when their gene repertoires were compared [8].

Phage-plasmids are also diverse as genomes. In the study by Pfeifer and Rocha, the RefSeq catalogue contained 3,585 phages, 1,416 phage-plasmids, and 20,274 plasmids [9]. That same study reported gene exchange between phage-plasmids and both phages and plasmids, including genes involved in bacterial defense, and inferred that some plasmids descended from P1-like phage-plasmids that had lost phage functions [9]. In a broader survey of public sequence databases, Mullet et al. identified 5,712 predicted phage-plasmid-like genomes, including previously reported elements [10]. Their accessory gene profiles differed across habitats [10].

Existing tools answer different questions depending on which elements they are designed to detect or classify. Several tools look for viral sequence. DeepVirFinder uses a convolutional neural network and returns a score and a p-value [11]. VirSorter2 uses several classifiers to find diverse viruses [12]. VirFinder uses k-mer frequencies to identify viral sequence [13]. VirSorter and VIBRANT recover viral sequences from microbial genomes [14,15]. None of these tools returns a phage-plasmid class. A second set of tools looks for plasmids. PlasmidFinder detects plasmid replicon sequences [16]. PlasFlow, cBar, and PlasClass separate plasmid sequence from chromosomal sequence [17,18,19].

A third set can assign more than one kind of element, and still has no phage-plasmid class. geNomad combines a nucleotide-sequence branch with a gene-marker branch to score virus, plasmid, and chromosome classes [20]. PPR-Meta classifies short metagenomic fragments as phage, plasmid, or chromosome [21]. A fourth set targets phage-plasmids. tyPPing detects phage-plasmids and assigns a type from conserved protein profiles [22]. In that tool, a type is a group defined by those protein profiles, and a sequence that does not meet the typing criteria stays untyped. MM-GRC uses phage and plasmid gene repertoires to detect phage-plasmids and to group them by shared genes [8].

We developed triMGE, a classifier that predicts phages, plasmids, and phage-plasmids as three separate classes, and that assigns a catalogue subtype to sequences identified as phage-plasmids. We investigated whether nucleotide composition alone could distinguish curated phages, plasmids, and phage-plasmids without gene calling at prediction time. We also assessed whether the same features could assign sequences already known to be phage-plasmids to predefined catalogue subtypes [9]. We compared k-mer frequencies, HyenaDNA embeddings, and their combination to test whether the embeddings added predictive value. We also evaluated how performance changed when related sequences were kept in the same partition. K-mer frequencies record local sequence patterns and can be counted without a gene call. HyenaDNA is a DNA language model trained at single-nucleotide resolution, with published models using contexts of up to about 1 Mb [23]. We used the checkpoint hyenadna-medium-160k-seqlen, whose context is 160 kb, and truncated longer sequences to that length. We evaluated triMGE on 4,248 curated sequences, with 1,416 phages, 1,416 plasmids, and 1,416 phage-plasmids. In that catalogue, subsets of phages and plasmids were assigned to viral clusters and plasmid taxonomic units using vConTACT v2 and COPLA, respectively [9,24,25]. Within each task, the feature representations were compared on the same data split. We then compared triMGE with geNomad, PPR-Meta, tyPPing, and MM-GRC, and with the viral detectors DeepVirFinder and VirSorter2.

## Results

### Three-class benchmark and model comparison

We built a balanced set of 4,248 genomic sequences, with 1,416 phage, 1,416 phage-plasmid, and 1,416 plasmid sequences (Fig 1A). The phage-plasmids carried the 15 subtypes used later, plus smaller groups that we set aside before subtyping (Fig 1A). We compared two representations of the same nucleotide sequence: HyenaDNA embeddings, which summarize long-range context, and k-mer frequencies, which summarize local composition (Fig 1B). Each sequence was then classified from those features, alone or joined, with logistic regression, a random forest, a support vector machine, a multilayer perceptron, or a convolutional neural network (Fig 1C).

**Fig 1.**
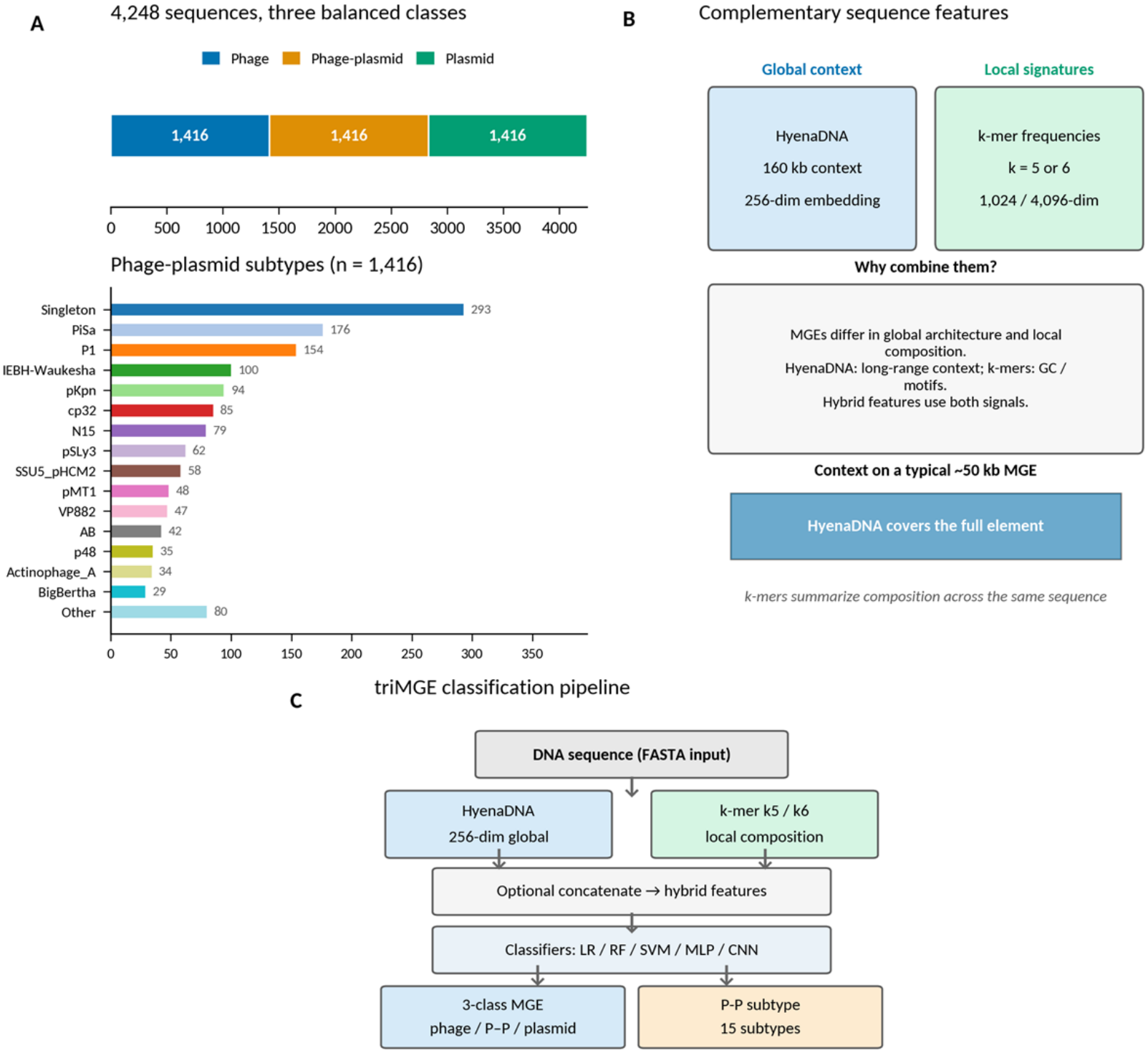
Dataset and classification pipeline. (A) The benchmark contains 4,248 curated sequences, with 1,416 sequences in each of three classes, and the phage-plasmid group sizes in that set. Fifteen catalogue subtypes are shown separately from the smaller groups collected as Other. (B) Sequence features used in triMGE: HyenaDNA embeddings (long-range context; 160 kb, 256 dimensions) and k-mer composition (k = 5 and k = 6). (C) Classification pipeline. DNA sequences are converted to HyenaDNA features, k-mer features, or both, and classified with logistic regression, a random forest, a support vector machine (SVM), a multilayer perceptron, or a convolutional neural network. The main three-class results use a stratified 70/15/15 split into training, validation, and test sets. A subtype is assigned only after a phage-plasmid call.

We compared using 5-mer (k5) and 6-mer (k6) frequencies, HyenaDNA embeddings, and their combinations as input data across different classifiers (Fig 2A-D). On the test set, a support vector machine using 5-mer frequencies (k5 SVM) reached 91.4% accuracy, 91.4% macro F1, and a macro area under the receiver operating characteristic curve (AUC) of 0.98. We used this model as the main three-class classifier. We also used the 5-mer SVM for fragment-length and relatedness-aware evaluations and as the primary subtype model. It ran on a CPU. The support vector machine (SVM) using 6-mers (k6 SVM) reached 91.7%, two more correct test sequences than k5. HyenaDNA alone with a random forest reached 89.2% (Fig 2B). The highest test accuracy came from a random forest on HyenaDNA joined to k5 frequencies: 92.3% accuracy, 92.3% macro F1, and a macro AUC of 0.98. A multilayer perceptron on the same hybrid, with seven sequence statistics added (length, GC content, AT content, and the fractions of A, T, G, and C), also reached 92.3%. The HyenaDNA + k5 random forest was 0.9 percentage points above the k5 SVM, 0.6 percentage points above the k6 SVM (Fig 2C), and 3.1 percentage points above HyenaDNA alone. The comparison with the k5 SVM changes both the classifier and the features. On the same test sequences the hybrid 5-mer SVM reached 90.8%. With k6 in place of k5, the hybrid random forest reached 91.7%, the same as the k6 SVM, and the HyenaDNA + k6 multilayer perceptron and SVM reached 91.8% and 90.9%. When length, GC content, AT content, and the four base fractions were added to the HyenaDNA + k-mer vectors, the random forest reached 91.8% with either k5 or k6. Accuracy, macro F1, and macro AUC for each classifier are shown in S1 Fig, and the full numbers are in S1 Table.

**Fig 2.**
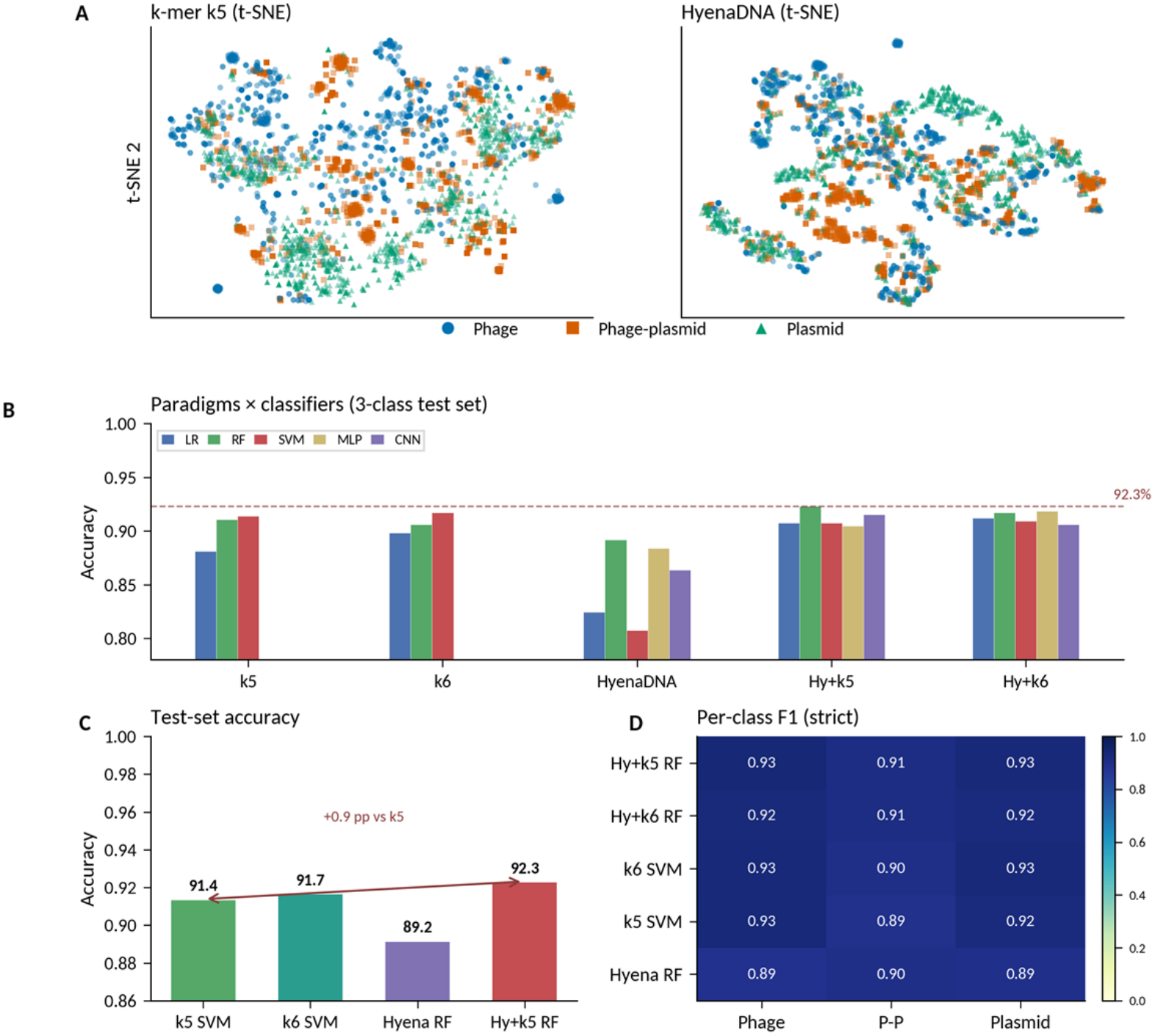
Sequence features and classifier performance. (A) t-SNE of the 4,248-sequence benchmark in k-mer (k = 5) feature space and in HyenaDNA embedding space, with a shared class legend. (B) Three-class test accuracy for k-mer (k = 5), k-mer (k = 6), HyenaDNA alone, HyenaDNA + k5, and HyenaDNA + k6 across classifiers. (C) Test accuracy for the k5 SVM, the k6 SVM, the HyenaDNA-only random forest, and the HyenaDNA + k5 random forest. The 0.9 percentage-point gain is relative to the k5 SVM. (D) Per-class F1 scores for these models, including the k6 SVM and the HyenaDNA + k6 random forest.

Five-fold cross-validation on all 4,248 sequences ranked the models differently from that single test split. The k5 SVM reached 90.8% ± 0.7%, the k6 SVM 90.8% ± 0.9%, and the HyenaDNA + k5 random forest 90.2% ± 1.0% (mean ± standard deviation across folds; S1 Table). The higher test-set accuracy of the hybrid random forest was not present in these folds. The length and base-composition variants were not part of this cross-validation. On this benchmark the k-mer representations were ahead of HyenaDNA alone.

### Phage-plasmids are the hardest class to predict

These scores were for the three classes only. On the test set, the k5 SVM was accurate for every class, and the three F1 scores sat close together (Fig 2D). Phage was the cleanest call, with precision 0.95, recall 0.92, and F1 0.93: a phage prediction was usually right, and most true phages were recovered. Plasmid was the class most often recovered, with recall 0.95, precision 0.89, and F1 0.92. The model rarely missed a plasmid, and the lower precision meant that some sequences from the other classes were placed there.

Phage-plasmid was the hardest of the three, with precision 0.90, recall 0.87, and F1 0.89. Of the 27 phage-plasmids the k5 SVM missed, 9 were called phage and 18 were called plasmid. The errors leaned toward plasmid, in the same direction as the lower plasmid precision. Adding HyenaDNA did not remove that pattern. The HyenaDNA + k5 random forest reached a phage-plasmid F1 of 0.91, and the phage-plasmids it missed were still split the same way: 10 called phage and 17 called plasmid. The k6 SVM and the HyenaDNA + k6 random forest reached phage-plasmid F1 scores of 0.90 and 0.91. The extra features moved this F1 by only a few hundredths, and phage-plasmid remained the class with the most errors. Per-class F1 scores that include the external tools are in S2 Fig. Confusion matrices for the best model of each feature set are in S3 Fig.

### HyenaDNA embeddings did not consistently improve accuracy

We next investigated the trade-off between increasing accuracy and compute cost using HyenaDNA. Counting k-mers took one pass over the sequence on a CPU. HyenaDNA took a forward pass on a GPU, with a 160 kb context. The difference in test accuracy was small relative to the additional computation. The HyenaDNA + k5 random forest differed from the k5 SVM, the 5-mer-only SVM, by 0.9 percentage points, about six of the 638 test sequences, and from the k6 SVM by 0.6 percentage points, about four sequences. The k5 SVM was also more accurate than the hybrid on both MinHash splits.

### External tools without a phage-plasmid label

Next, we sought to compare our classifier, triMGE, with other publicly available tools: geNomad, PPR-Meta, DeepVirFinder, and VirSorter2, using each tool’s own output labels (Fig 3, Table 1, S2 Table). On the matched test set of 638 sequences, geNomad reached accuracy of 65.0% and PPR-Meta 61.6%. On the full benchmark their strict accuracies were 65.3% (macro F1 = 0.53) and 62.5% (macro F1 = 0.51). Macro F1 here is the unweighted mean of the F1 scores for phage, phage-plasmid, and plasmid, recomputed from the predictions. geNomad had no phage-plasmid output, so every true phage-plasmid was scored as an error and its phage-plasmid F1 score was 0. Its other F1 scores were 0.71 for phage and 0.88 for plasmid. Under a relaxed count, 99.5% of phage-plasmids were classified as viruses (1,111) or plasmids (298), and 7 were classified as chromosome. On phages and plasmids alone, geNomad reached 98.0% accuracy.

**Fig 3.**
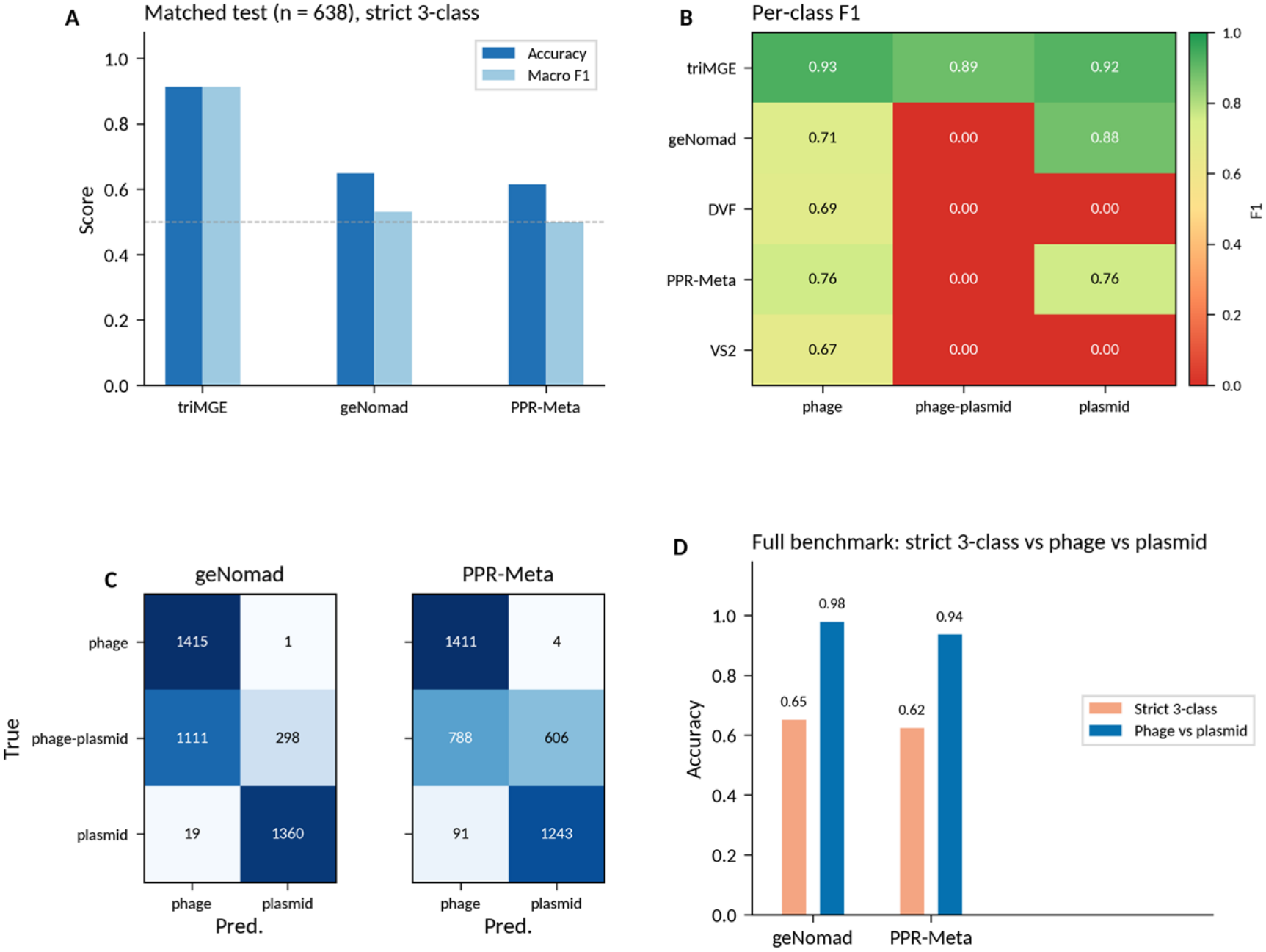
Three-class comparison with external tools. (A) Strict three-class accuracy and macro F1 on the matched test set (n = 638) for the triMGE 5-mer SVM, geNomad, and PPR-Meta. DeepVirFinder and VirSorter2 are excluded from this panel. Their binary accuracies on the sequences they scored are in Table 1. (B) Per-class F1 scores. triMGE is the 5-mer SVM on the matched test set. The other tools are scored on the full benchmark, or on the scored subset for DeepVirFinder and VirSorter2. Phage-plasmid F1 is 0 for any tool without this label. (C) Confusion matrices for geNomad and PPR-Meta on the full benchmark. (D) Full-benchmark accuracy for geNomad and PPR-Meta under the strict three-class rule, and for phage versus plasmid only, with phage-plasmids left out of the score.

**Table 1.** Three-class classification of phages, plasmids, and phage-plasmids.

| **Method** | **Matched test accuracy (n = 638)** | **Full benchmark accuracy** | **Excluding phage-plasmids** | **Coverage** | **Output classes** |
|---|---|---|---|---|---|
| triMGE (k-mer k5 SVM) | 0.914 | — | — | 100% | phage, phage-plasmid, plasmid |
| triMGE (HyenaDNA+k5 RF) | 0.923 | — | — | 100% | phage, phage-plasmid, plasmid |
| triMGE (HyenaDNA RF) | 0.892 | — | — | 100% | phage, phage-plasmid, plasmid |
| geNomad | 0.650 | 0.653 | 0.980 | 100% | virus, plasmid, chromosome |
| PPR-Meta | 0.616 | 0.625 | 0.937 | 100% | phage, plasmid, chromosome |
| DeepVirFinder | — | 0.639 | — | 76.7% | viral, non-viral |
| VirSorter2 | 0.501 | 0.499 | — | 66.8% | viral, non-viral |

DeepVirFinder returned classification scores for 3,259 of 4,248 sequences (76.7%), and most unscored sequences were plasmids. On the scored sequences it reached a binary accuracy of 63.9% and a macro F1 score of 0.63. The same binary accuracy was not stored for the 638 test sequences. Phage recall was 93.6%, but precision was 55%, because many phage-plasmids and some plasmids were also called viral.

PPR-Meta assigned the 1,416 true phage-plasmids to phage (788), plasmid (606), or chromosome (22). With phage-plasmids removed from the score, it reached 93.7% accuracy on the 2,832 phages and plasmids.

VirSorter2 scored 2,836 of the 4,248 sequences, and the 1,412 unscored sequences were mostly plasmids. All scored sequences were classified as viral, resulting in a binary accuracy of 49.9%. Confusion matrices for geNomad, PPR-Meta, and VirSorter2 are shown in S4 Fig.

### Classification accuracy declines on shorter fragments

We next evaluated the model robustness and sensitivity to fragment length. One-versus-rest receiver operating characteristic curves separated all three classes when the features were k-mers or the hybrid, with AUC values usually between 0.94 and 0.98. Phage-plasmid had the lowest AUC of the three (Fig 4A). To test sequence length, we drew random fragments and retrained the k-mer (k = 5) models as described in the Methods. The SVM reached 0.91 on full-length sequences, 0.93 on 50 kb fragments, 0.88 on 10 kb fragments, and 0.70 on 1 kb fragments. Logistic regression fell the most, from 0.88 at full length to 0.60 at 1 kb. The 50 kb value came from a model retrained on fragments, so it did not mean that a 50 kb contig was easier to classify than a complete element (Fig 4B).

**Fig 4.**
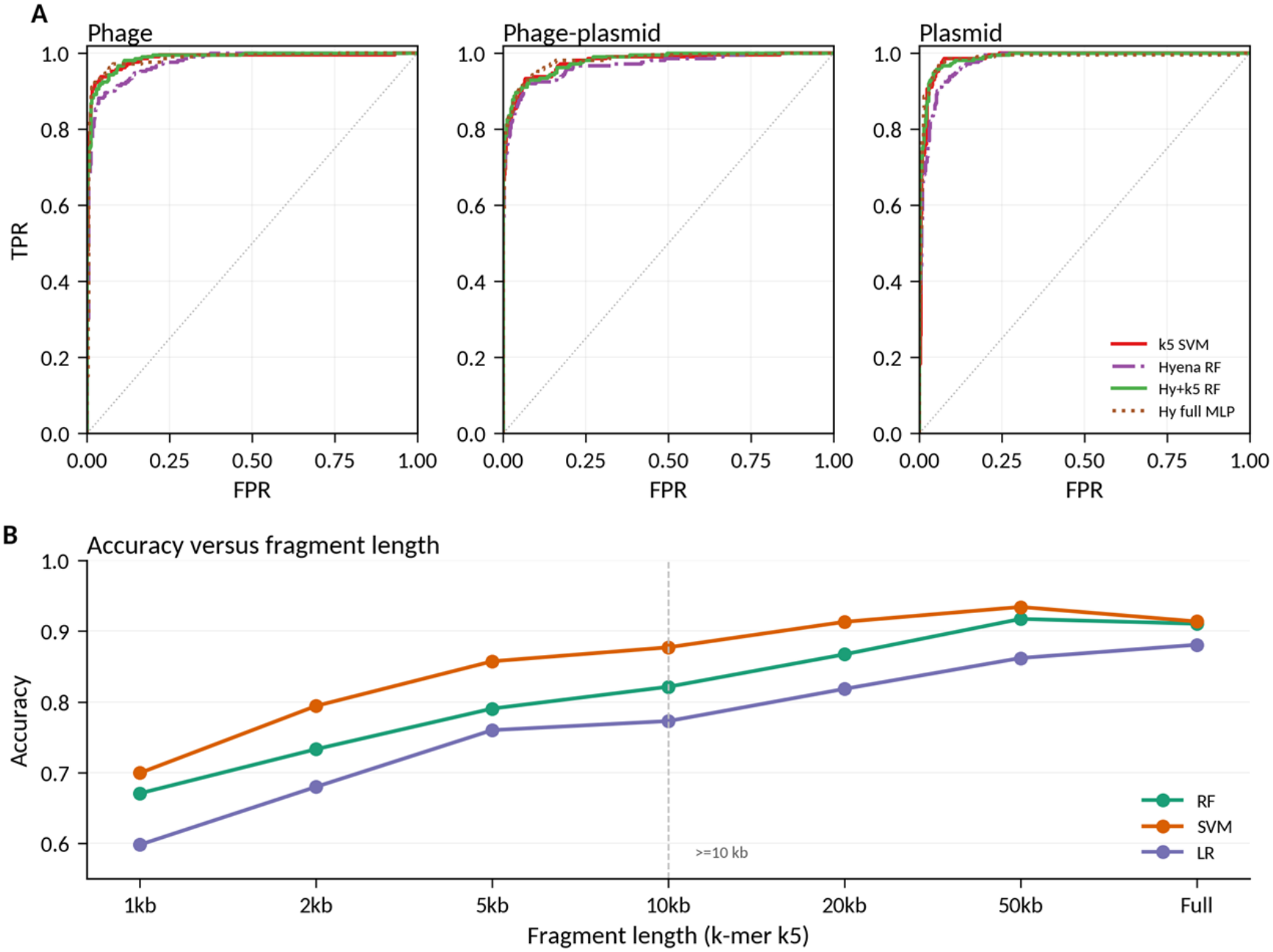
Class separation and fragment length. (A) One-versus-rest receiver operating characteristic curves for phage, phage-plasmid, and plasmid, for k-mer, HyenaDNA-only, and hybrid feature sets. (B) Accuracy against fragment length for k-mer (k = 5) features with a random forest, an SVM, and logistic regression. Models were retrained at each fragment length. Accuracy fell at 1 kb. The SVM reached 0.93, 0.88, and 0.70 at 50 kb, 10 kb, and 1 kb.

### Subtype prediction among known phage-plasmids

We evaluated subtype assignment separately on sequences already known to be phage-plasmids. The reference labels are broad categories mapped from MM-GRC type annotations, including named groups such as P1, N15, and SSU5 [28] and the residual label Singleton. We retained 15 mapped categories with at least 20 sequences each, covering 1,336 of the 1,416 phage-plasmids. The source table and mapping rules are specified in Methods.

The best-performing subtype model was the 5-mer SVM with a radial basis function kernel. It reached 92.2% accuracy (247/268), a macro F1 score of 92.8%, and a macro AUC of 0.99 on the subtype test set. Adding HyenaDNA did not improve on k-mer composition: the HyenaDNA + k5 SVM reached 90.3%, and the HyenaDNA-only random forest reached 85.1%. Fig 5A shows the 1,336 sequences in k-mer and HyenaDNA feature spaces. Both views showed some separation by subtype; classification accuracy was higher for the 5-mer SVM than for the embedding-based models tested here. Classifier comparisons and per-group F1 scores for the best model are in Fig 5B and Fig 5C, a row-normalized confusion summary is in Fig 5D, and the full 15 by 15 confusion matrix is in S5 Fig.

**Fig 5.**
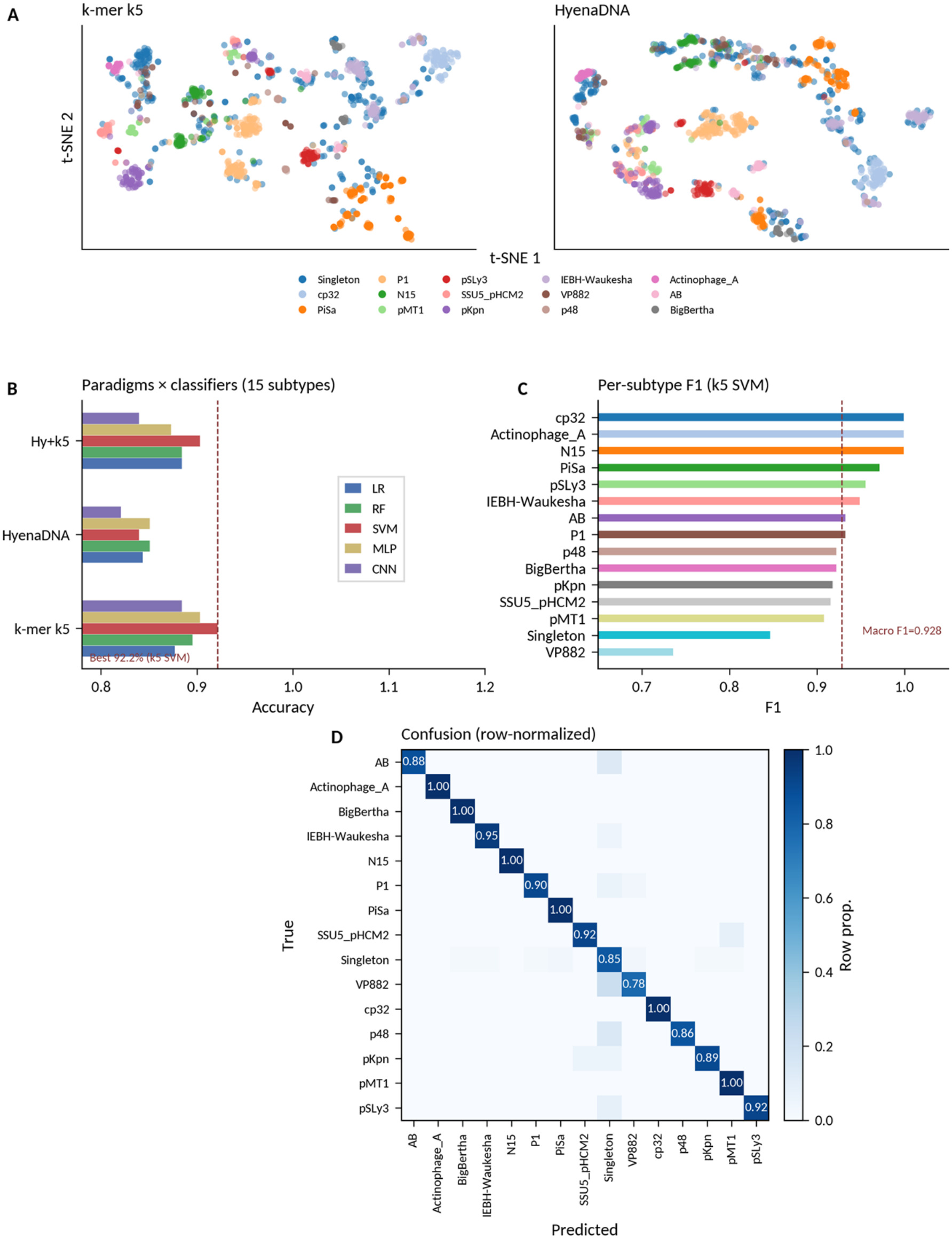
Phage-plasmid subtype classification. (A) t-SNE ordination of phage-plasmid groups in k-mer (k = 5) feature space and in HyenaDNA embedding space, with a shared legend. (B) Accuracy by classifier and feature set on the subtype test set. The highest value, 92.2% (247/268), is from the k-mer k5 SVM. (C) Per-subtype F1 scores for the k-mer k5 SVM. (D) Row-normalized confusion summary.

The published tyPPing assignment script assigned one of its 10 protein-profile types to 599 of 1,416 sequences (42.3%) and left the other 817 untyped. Excluding low-confidence calls left 549 typed sequences (38.8%). A tyPPing type was not the same object as a triMGE subtype: tyPPing applied profile-based typing criteria, and triMGE was trained on broad labels mapped from the catalogue MM-GRC type strings. The partition and replication profile rules identified 1,132 of 1,416 sequences (79.9%) as phage-plasmids. The relatedness cutoff of 0.4 was not applied, and these calls did not return subtypes. triMGE returned a subtype prediction for every sequence in the filtered set of 1,336 phage-plasmids. Its accuracy was evaluated on the 268 test sequences. Per-subtype F1 scores and coverage for triMGE and tyPPing are compared in Fig 6.

**Fig 6.**
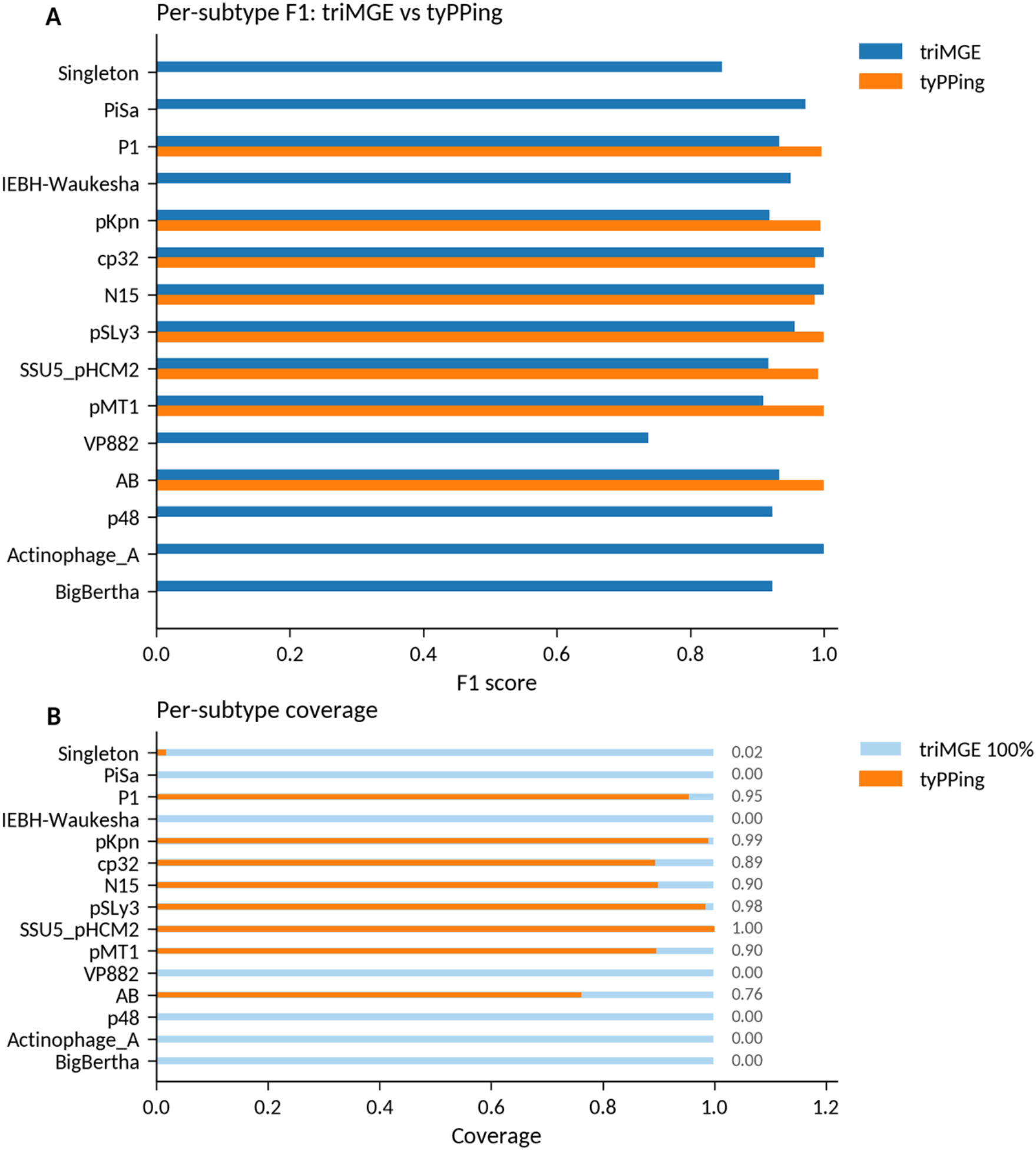
Phage-plasmid subtyping against tyPPing. (A) Per-subtype F1 scores. The triMGE bars are the 5-mer SVM on the 268 subtype test sequences, which were already known to be phage-plasmids. The tyPPing bars use only sequences among the 1,416 that received a mapped type, not the same test set as the triMGE bars. Subtypes with no mapped call are drawn at 0, as is Singleton (F1 = 0 on five mapped sequences). No summary line is shown. P1_1 and P1_2 were mapped to P1, and AB_1 to AB. We defined this mapping for the comparison; the tyPPing type names are from [22]. pKpn, cp32, N15, pSLy3, SSU5_pHCM2, and pMT1 kept those names. The 13 sequences called pCAV by tyPPing were not mapped. (B) Coverage, reported separately from the 92.2% test accuracy. triMGE returns a subtype prediction for every sequence in the filtered set of 1,336 phage-plasmids. tyPPing types 599 of 1,416 (42.3%). Excluding low-confidence calls leaves 549 (38.8%).

### Accuracy is lower on relatedness-aware splits, especially for subtyping

We evaluated how performance changed when related sequences were assigned to the same partition. At each Mash distance threshold [26], we linked sequences at or below the threshold and kept each connected component intact when constructing the training and test partitions. These relatedness-aware test sets therefore differed from the random test sets.

At D ≤ 0.05, 2,345 of 4,248 sequences sat in components of at least two sequences, and the largest component contained 183 sequences. No sequence was removed from the 4,248. Relative to the original split (2,973 training, 637 validation, and 638 test sequences), this split had 2,976 training, 636 validation, and 636 test sequences, with 212 sequences of each class in the test set. On that test set the 5-mer SVM reached 85.8% (546/636), the 6-mer SVM 85.5% (544/636), and the HyenaDNA + k5 random forest 83.0% (528/636) (Table 2). For subtypes, no sequence was removed from the 1,336. The test set contained 176 sequences, compared with 268 in the random subtype split, and the training set contained 1,160, compared with 1,068, because a component entered the test set only when every subtype inside it stayed within the 20% target. The 5-mer SVM reached 69.3% (122/176), with all 15 subtypes represented (S3 Table).

**Table 2.** Three-class accuracy across evaluation settings.

| **Model** | **Random test set** | **Five-fold CV** | **MinHash D ≤ 0.05** | **MinHash D ≤ 0.10** |
|---|---|---|---|---|
| 5-mer SVM | 0.91 (583/638) | 0.91 ± 0.01 | 0.86 (546/636) | 0.75 (475/636) |
| 6-mer SVM | 0.92 (585/638) | 0.91 ± 0.01 | 0.85 (544/636) | 0.74 (472/636) |
| HyenaDNA + k5 random forest | 0.92 (589/638) | 0.90 ± 0.01 | 0.83 (528/636) | 0.67 (426/636) |

At the higher-distance grouping threshold (D≤0.10), no sequences were removed from the three-class benchmark. The split again comprised 2,976 training, 636 validation, and 636 test sequences. The same three models reached 74.7% (475/636), 74.2% (472/636), and 67.0% (426/636), respectively (Table 2). Single-linkage grouping at this threshold produced a component containing 870 sequences. For subtyping, PiSa (176 sequences) was absent from one partition and was excluded from the evaluation. The remaining 1,160 sequences were divided into 1,001 training and 159 test sequences. The subtype SVM reached 69.8% accuracy (111/159) across 14 subtypes (S3 Table). Both the test sequences and the set of evaluated subtypes differed from those at D≤0.05. Accuracy was lower on the grouped splits than on the random splits for both tasks. Because the training and test sets differed across splits, these comparisons do not isolate the effect of relatedness on accuracy.

## Discussion

Five-mer frequencies distinguished curated phages, plasmids, and phage-plasmids without gene calling at prediction time. The same features supported subtype assignment among known phage-plasmids, but accuracy dropped more for subtyping than for three-class prediction when related sequences were kept in the same partition. Because the training and test sets also differed between evaluation settings, these comparisons show sensitivity to the split design but do not isolate the effect of sequence relatedness. triMGE is available at https://github.com/mdkarimuddin/triMGE-cpu.

triMGE uses nucleotide composition to predict phage-plasmids as a distinct class alongside phages and plasmids. VirFinder and PlasFlow use nucleotide composition for viral and plasmid detection, respectively [13,17], and PPR-Meta and geNomad distinguish phages or viruses, plasmids, and chromosomes [20,21]. Neither of the latter tools has a dedicated phage-plasmid label. Methods designed to detect or type phage-plasmids draw on different evidence: tyPPing matches conserved protein profiles [22], the Pfeifer et al. screen uses partition and replication profiles among its criteria [8], and Mullet et al. use hallmark-protein features from mobileOG-db [10,27]. Our results show that a distinct phage-plasmid label can also be predicted from k-mer frequencies on a curated benchmark.

Under strict three-class scoring, every phage-plasmid was counted as a mismatch for geNomad and PPR-Meta because neither tool has a dedicated phage-plasmid label [20,21]. Both achieved high accuracy when evaluated only on curated phages and plasmids. For the viral detectors DeepVirFinder and VirSorter2 [11,12], we instead report binary accuracy on sequences for which each tool returned a score. Unscored sequences were excluded, not treated as nonviral predictions.

A dedicated phage-plasmid label preserves a distinction relevant to studies of horizontal gene transfer. For example, antibiotic resistance transfer through infection followed by lysogenic conversion has been demonstrated for a P1-like phage-plasmid [4]. triMGE predicts element class, not resistance genes or transfer potential. Its predictors use nucleotide sequence alone, although the reference labels come from catalogue curation and, for subtyping, mapped MM-GRC type annotations.

Phage-plasmids were the hardest of the three classes to classify, and the phage-plasmids that triMGE misclassified were called either phage or plasmid. Comparative genomics supports gene exchange with both classes and suggests that some plasmids descended from P1-like phage-plasmids after loss of phage functions [9]. This evolutionary overlap offers one possible explanation for the errors, but we did not examine the gene content of the misclassified sequences. The distinction between prediction coverage and accuracy also matters for subtyping. tyPPing can leave sequences untyped when its profile-based criteria are not met [22], whereas triMGE assigns one of its trained labels to every sequence submitted to the subtype classifier. A returned label does not establish that it is correct or that the element belongs to a group represented in training. The two tools also use different type definitions, so their coverage figures should not be interpreted as a head-to-head accuracy comparison.

The feature comparisons support 5-mer frequencies as a practical representation, but they do not establish which aspects of composition drive the predictions. In this balanced set the mean GC content was 49.6% for phages, 47.0% for plasmids, and 44.8% for phage-plasmids. Phage-plasmids had the lowest mean GC content, but class means do not establish whether GC alone would be sufficient for classification. The modest test-set gain of the hybrid random forest did not persist in cross-validation, and the hybrid SVM did not improve on the 5-mer-only SVM on that test set. We used frozen HyenaDNA embeddings and truncated long sequences for the embedding, so these results do not rule out gains from other ways of using sequence context. In the study by Pfeifer et al. [8], the N15 family was reported almost entirely in *Klebsiella* and the curated AB sequences in *Acinetobacter*, so some of the signal may reflect host composition. We did not separate host-associated effects from element-related effects.

The benchmark used balanced classes from a curated RefSeq catalogue. The subtype classifier assigns sequences to broader mapped categories rather than identifying them as individual reference genomes such as P1, N15, or SSU5 [5,7,28]. The fragment experiments evaluated models refit at each tested length and therefore do not establish how the released model performs on short contigs.

We evaluated one grouped split at each distance threshold, so the reported accuracies do not quantify variation across alternative grouped partitions. Future work could evaluate the released workflow end to end on an independent benchmark to assess how errors in three-class prediction affect downstream subtype assignment.

In conclusion, 5-mer frequencies distinguished curated phages, plasmids, and phage-plasmids without gene calling at prediction time. The same features supported assignment of catalogue-derived subtypes to known phage-plasmids, although accuracy declined more for subtyping than for three-class prediction when related sequences were kept together. These evaluations establish performance for the two tasks separately, not the end-to-end accuracy of the released workflow or its performance on metagenomic sequences.

## Materials and Methods

### Benchmark dataset and reference labels

The benchmark comprised 4,248 mobile genetic element sequences from the RefSeq catalogue curated by Pfeifer and Rocha [9], which we retrieved from NCBI by accession. The catalogue contains 3,585 phages, 1,416 phage-plasmids, and 20,274 plasmids. To balance the classes, we included all phage-plasmids and selected 1,416 phages and 1,416 plasmids at random. The three-class labels followed this curation. For subtyping, we used the MGE type MM-GRC field in S1_All_MGE_information_table.xlsx from the Phage-plasmids repository, commit b1ebd0f (7 August 2025) [29]. That file is not Supplementary Dataset 1 of Pfeifer and Rocha [9]. A minimum of 20 sequences applied to the Group_cluster field of that supplement does not reproduce this cohort. The accession-to-subtype table will be released with the benchmark. Related type strings were mapped to one broad name before the size filter. P1_1, P1_2, and the P1 community were mapped to P1, and AB_1, AB_2, and the AB community to AB. Strings matching PiSa, N15, pKpn, cp32, pSLy3, SSU5, pMT1, IEBH, VP882, p48, Actino, BigBertha, F116, pLP39, pBS32, pCAV, or phiGIL were mapped to those names. A type that matched none of these names, and was not marked as a plasmid, was placed in a residual category called Singleton. Singleton pooled these remaining labels, including small MM-GRC communities (293 sequences in the retained set). It is not a direct rename of Not_assigned, and it is not a single gene-repertoire group like P1. PiSa and Actinophage A were not curated groups in the 2021 survey [8]. We then kept categories with at least 20 sequences. That filter left 15 categories and 1,336 of the 1,416 phage-plasmids. F116 (19), pLP39 (18), pBS32 (15), pCAV (14), and phiGIL16c (12) were left out, as were two sequences whose type string marked them as plasmids. We imposed no sequence-length or assembly-quality filters beyond the sequence cleaning described under Feature extraction. Sequence length and GC content by class are in S4 Table.

We stored labels in tab-separated files. Three-class tools received one concatenated FASTA file of all 4,248 sequences. Tools that only detect or type phage-plasmids received a second FASTA file of the 1,416 phage-plasmid sequences. Sequence identifiers were harmonized so that every tool output could be matched to its label.

### Feature extraction

We used the nucleotide sequence as input, without gene prediction. Each sequence was converted to upper case, and only A, C, G, and T were kept. Sequences shorter than 100 bp after this step were discarded before the classes were sampled. Every feature set used the same cleaned sequence.

#### K-mer frequency vectors (local composition)

For a sequence *s* of length *L* and each word *w* in the set *𝒲_k_* of all 4*^k^* words of length *k* over {A, C, G, T}, the feature value was the relative frequency

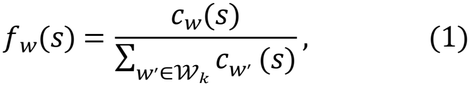

where *c_w_*(*s*) is the number of positions *i* = 1,…,*L* ― *k* + 1 at which *w* occurs in *s*. Words were counted on the given strand and were not merged with their reverse complements, giving 1,024 features for *k* = 5 and 4,096 for *k* = 6. These vectors describe oligonucleotide composition, including base composition and short motifs, and they were computed over the full length of each sequence.

#### HyenaDNA embeddings (long-range context)

We used the pretrained HyenaDNA checkpoint hyenadna-medium-160k-seqlen (hidden dimension 256) without fine-tuning [23,30]. The HyenaDNA paper supports single-nucleotide models with contexts up to about 1 Mb [23]. Truncation to the 160 kb checkpoint length was our preprocessing choice. Each sequence was tokenized at single-nucleotide resolution and truncated to the first *L*′ = min(*L*,160,000) positions. With ***h****_i_* ∈ ℝ^256^ the final-layer hidden state at position *i*, the embedding was the mean

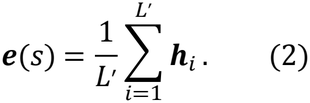

#### Hybrid features

To combine local and long-range information, we concatenated the embedding and a k-mer vector,

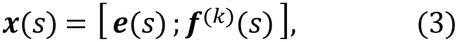

giving 1,280 features for HyenaDNA + k5 and 4,352 for HyenaDNA + k6. In a further variant we appended seven sequence statistics to each hybrid: length, GC content, AT content, and the fractions of A, T, G, and C. S1 Table reports these variants.

### Model training and data splits

For the k-mer feature sets we trained logistic regression, a random forest, and a support vector machine (SVM) with a radial basis function kernel. For HyenaDNA and the hybrid feature sets we also trained a multilayer perceptron and a one-dimensional convolutional neural network. Hyperparameters were fixed before training. We did not run a hyperparameter search. Except for the random forest, which used unscaled features, each feature was standardized with the mean and standard deviation of the training set. The multilayer perceptron used early stopping on an internal 15% of the training set, as implemented in scikit-learn. The convolutional network was trained with the Adam optimizer. Training stopped when the validation loss had not improved for 10 epochs, and the weights with the lowest validation loss were restored.

The benchmark was divided once by stratified sampling (seed 42) into training (70%), validation (15%), and test (15%) sets of 2,973, 637, and 638 sequences. All feature sets and classifiers used this split. Models were fit on the training set. The validation set was used only for early stopping of the convolutional network. Unless stated otherwise, reported metrics refer to the test set (n = 638). As a complementary check, logistic regression, random forest, and SVM models were also evaluated by stratified five-fold cross-validation over all 4,248 sequences (seed 42), independently of the fixed split (S1 Table).

Phage-plasmid subtyping used a separate split. Mapped categories with fewer than 20 sequences were excluded, leaving 1,336 sequences in 15 subtypes. These were split 80/20 into training and test sets, stratified by subtype (random_state = 42), giving 1,068 training and 268 test sequences. We trained logistic regression, a random forest, a radial-basis SVM with C = 10, and a multilayer perceptron on k5, HyenaDNA, and HyenaDNA + k5 features, and measured subtype accuracy on the test portion.

Feature extraction and model training were implemented in Python, with PyTorch for HyenaDNA and the convolutional network and scikit-learn for the other classifiers. Random seeds were fixed. The analyses were run on the Puhti supercomputer at CSC. HyenaDNA embeddings used two NVIDIA V100 GPUs and 128 GB of memory. geNomad was version 1.11.2. We release two command-line pipelines that implement the same two steps. triMGE-cpu classifies with the 5-mer support vector machines reported here and needs only Python. triMGE-gpu classifies the three classes with the HyenaDNA + k5 random forest and assigns subtypes with the same 5-mer model, and it needs a GPU. The public triMGE-cpu code, weights, and a browser demo are linked under Data availability.

### Comparator tools and settings

We compared triMGE with six published tools. They differ in the labels they return.

#### geNomad

geNomad uses sequence and marker information to score chromosome, plasmid, and virus classes [20]. We ran geNomad v1.11.2 in an Apptainer container with default settings on the full 4,248-sequence FASTA file. The call used here is the highest of chromosome_score, plasmid_score, and virus_score in the aggregated classification table (benchmark_all_sequences_aggregated_classification.tsv). That rule is separate from geNomad’s filtered virus and plasmid reports [20]. Under strict three-class scoring, we treated predictions for curated phage-plasmids as mismatches because geNomad does not return that label.

#### DeepVirFinder

DeepVirFinder uses a convolutional neural network to separate viral from non-viral sequences [11]. We ran it on a single thread and called a sequence viral when its score exceeded 0.5 and its p-value was below 0.05. We evaluated it as a binary viral detector on the scored sequences.

#### VirSorter2

VirSorter2 detects viral sequences with separate classifiers for different viral groups [12]. We ran it in an Apptainer container, split the jobs by class (phage, plasmid, phage-plasmid) on local NVMe storage, and merged the outputs afterwards.

#### PPR-Meta

PPR-Meta uses deep learning to classify sequence fragments as phage, plasmid, or chromosome [21]. We ran the multifractal/ppr-meta image (v0.3.1) in Apptainer on the full benchmark FASTA file. Like geNomad, PPR-Meta has no phage-plasmid class, so phage-plasmids were counted as errors under the strict three-class rule.

#### tyPPing

tyPPing detects phage-plasmids and assigns them to 10 known types from conserved protein profiles [22]. We predicted proteins with Prodigal and searched them with HMMER against the tyPPing signature profiles. Types were then assigned with tyPPing.R, using those protein, genome-size, and HMMER tables as its inputs. A sequence with no assigned type was recorded as untyped.

#### MM-GRC

The gene-repertoire screen of Pfeifer et al. uses plasmid replication and partition profiles and groups elements by weighted gene-repertoire relatedness [8]. For this comparison, we applied only the MM-GRC profile rules to the 1,416 known phage-plasmids: a sequence met the detection criteria if it had at least two partition profiles, or at least one replication profile and one partition profile. The toolkit’s relatedness cutoff of 0.4 for comparison to known phage-plasmids [31] and its separate random forest for screening plasmid databases were not used. We used the profile rules for detection, not subtype assignment.

All tools were run on Puhti at CSC under SLURM, in containers or conda environments. Each output was mapped onto our sequence identifiers and label set with custom parsers.

### Evaluation protocols and performance metrics

We did not retrain or fine-tune the external tools on our benchmark. We used the full 4,248-sequence benchmark as input for geNomad, PPR-Meta, DeepVirFinder, and VirSorter2, following the tool-specific procedures above. We evaluated DeepVirFinder and VirSorter2 as binary viral detectors on sequences for which each tool returned a score. We excluded unscored sequences rather than counting them as nonviral predictions. tyPPing.R was applied to the 1,416 phage-plasmids, using the Prodigal proteins and the HMMER search already prepared for those sequences. Detection on those sequences used the partition and replication profile rules, and the relatedness cutoff of 0.4 was not applied. We mapped outputs to the benchmark labels as described below and used scoring rules appropriate to each tool’s output. Table 1 reports results on the 638-sequence test split where available, alongside the benchmark-wide results.

For the three-class task we report strict accuracy and macro F1, which require the predicted label to match the curated label, together with precision, recall, and F1 for each class. For a set of classes *C*, with precision *P_c_* and recall *R_c_* for class *c*,

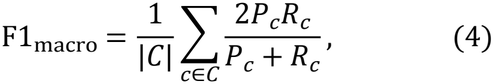

and macro AUC is the unweighted mean of the one-versus-rest areas under the ROC curve. For the external-tool comparison, C is phage, phage-plasmid, and plasmid. A chromosome or non-viral call is scored as a mismatch on the curated class. It is not added as a fourth class in the average. For phage-plasmids we also report a relaxed count in which a virus or plasmid call counts as a partial hit, and accuracy on the 2,832 phages and plasmids alone. Confusion matrices are given for each external tool. A tool without a phage-plasmid label has a phage-plasmid F1 of 0 under the strict rule, so we also report its phage-versus-plasmid accuracy, to summarize performance when only the curated phage and plasmid classes are considered. For subtyping we report accuracy, macro F1, and macro AUC over 15 subtypes for triMGE, the fraction typed by tyPPing.R, and the fraction of the 1,416 phage-plasmids called by the partition and replication profile rules. We calculated tyPPing coverage with and without low-confidence calls. The profile-rule fraction is not the detection rate of the full MM-GRC procedure, because the relatedness cutoff of 0.4 was not applied.

### Fragment-length evaluation

To assess sequence length, we used the same training and test genomes as the three-class split (seed 42). For each target length (1, 2, 5, 10, 20, and 50 kb), we drew up to three random substrings from each genome and kept genomes shorter than the target whole. Each fragment inherited the training or test assignment of its source genome, so no fragment from a test genome was used in training. We counted 5-mers on the fragments, refit logistic regression, a random forest, and an SVM on the training fragments, and evaluated these models on the test fragments. Full-length values came from the k5 models trained on the original sequences.

### Relatedness-aware splits (MinHash)

To test whether accuracy depends on related sequences shared between training and test, we added a split based on MinHash distances. It supplements the stratified random split, which remains the primary benchmark, and it was fixed before its accuracies were computed. Each genome was sketched with a canonical 21-mer MinHash of size 1,000. Pairwise distances were the Mash distance [26],

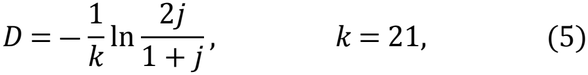

where *j* is the Jaccard index estimated from the two sketches. Mash distance can approximate one minus average nucleotide identity (ANI) under suitable conditions and can also reflect differences in genome size and gene content [26]. We used it as a whole-sequence relatedness measure and did not calculate ANI. MinHash allowed pairwise comparisons after each genome had been sketched once. Two thresholds, D ≤ 0.05 and D ≤ 0.10, were set in advance. These are Mash distance thresholds, not measured ANI cutoffs. We used the following single-linkage partitioning protocol. Sequences linked at or below a threshold were joined by single linkage, and each resulting component was assigned as a whole to training, validation, or test (seed 42). The test target was 212 sequences per class. A component was added to the test set only if it did not push any class over that target. The validation set was filled from the remaining components by the same rule. No sequence was removed. At both thresholds the sets were 2,976 training, 636 validation, and 636 test sequences, compared with 2,973, 637, and 638 in the stratified random split. The 5-mer SVM, the 6-mer SVM, and the HyenaDNA + k5 random forest were fit on the training sequences only, with the settings used for the random split.

For subtyping, the same distances were restricted to the 1,336 sequences retained in the mapped subtype cohort. Components were assigned to the test set with a 20% target within each subtype (seed 42). A component entered the test set only if every subtype it contained stayed within that target. The subtype model was the 5-mer SVM with C = 10. At D ≤ 0.05 all 1,336 sequences remained, with 1,160 training and 176 test sequences, compared with 1,068 and 268 in the random subtype split. At D ≤ 0.10, PiSa (176 sequences) was missing from one side and was left out of the accuracy. The other 1,160 sequences were divided into 1,001 training and 159 test sequences. As a check, we also refit the 5-mer and 6-mer three-class SVMs on the original random split.

### Use of AI tools

Claude (Anthropic) was used in this study in two ways. For the analysis, it debugged feature-extraction, training, evaluation, and figure scripts under the authors’ direction, and ran scripts in the CSC Puhti computing environment. The authors reviewed the code and checked all reported values against the script outputs. For the manuscript, it edited author-written text for language, clarity, and organization, and drafted some passages that the authors then revised. The authors checked every citation against its source. The study design, the choice of benchmark and comparator tools, and all interpretations and conclusions are the authors’ own. No AI tool was used to generate or alter data. The authors take full responsibility for the content of the manuscript.

## Data availability

Benchmark sequences were retrieved from NCBI RefSeq, and the accessions and MGE type MM-GRC annotations were taken from https://github.com/EpfeiferNutri/Phage-plasmids. The sequences remain subject to the NCBI and RefSeq terms of use. The triMGE-cpu code and the 5-mer model weights are available under the MIT licence at https://github.com/mdkarimuddin/triMGE-cpu. A browser demo of that classifier is at https://trimge-cpu-wxkbzdebrh3nejpcjdhjum.streamlit.app/.

## Author contributions

Md. Karim Uddin: conceptualization, data curation, formal analysis, investigation, methodology, software, validation, visualization, writing of the original draft, and review and editing of the manuscript. Tommi Vatanen: supervision and review and editing of the manuscript.

## Supporting information

**S1 Table.** Metrics for each triMGE configuration.

**S2 Table.** Per-class precision, recall, and F1.

**S3 Table.** Subtype accuracy on the random split and the MinHash splits. The three-class accuracies for these splits are in Table 2.

**S4 Table.** Sequence length and GC content by class.

**S1 Fig.**
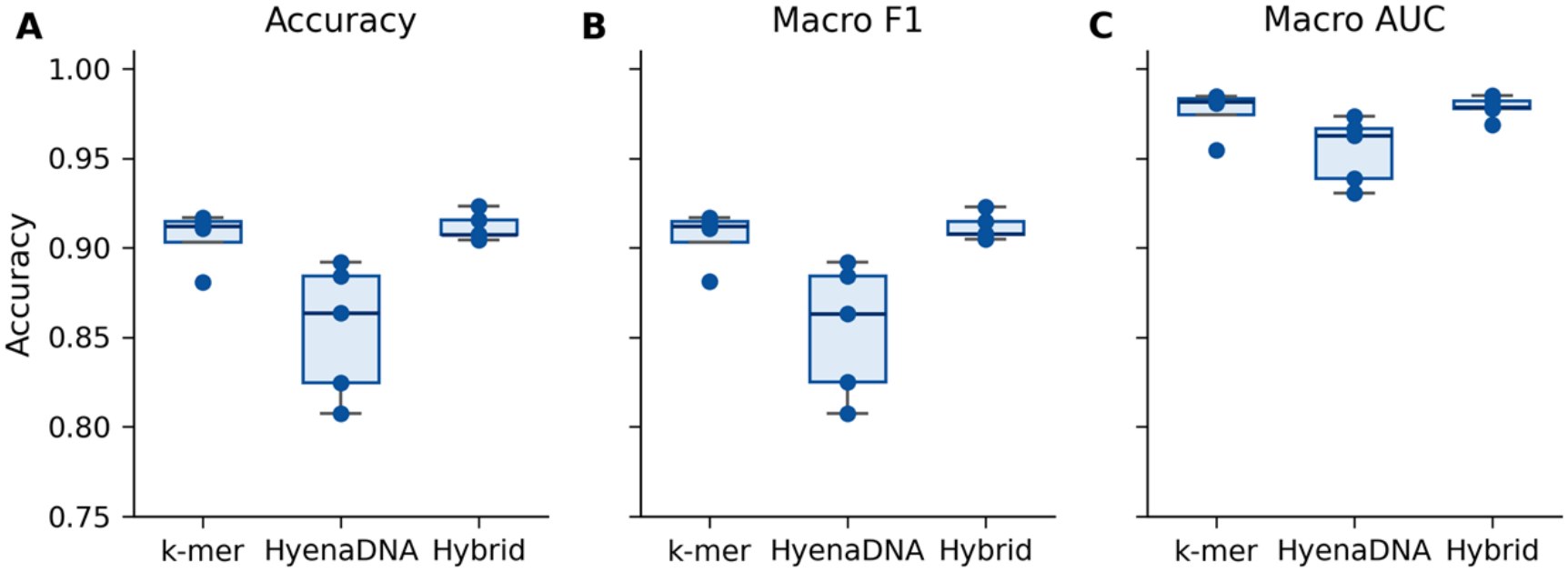
Test-set accuracy, macro F1, and macro AUC by sequence representation. Each point is one classifier scored on the same stratified test set (n = 638). The k-mer group contains logistic regression, a random forest, and a support vector machine (SVM) on 5-mer frequencies, plus an SVM on 6-mer frequencies. The HyenaDNA group contains logistic regression, a random forest, an SVM, a multilayer perceptron, and a convolutional network trained on the embedding alone. The hybrid group contains the same five classifiers trained on the HyenaDNA embedding joined to 5-mer frequencies. (A) Accuracy. (B) Macro F1, the unweighted mean of the per-class F1 scores. (C) Macro AUC, the unweighted mean of the one-versus-rest areas under the receiver operating characteristic curve. Boxes show the median and interquartile range. The vertical axis is shared and starts at 0.75. These panels are the fixed test split, not the five-fold cross-validation.

**S2 Fig.**
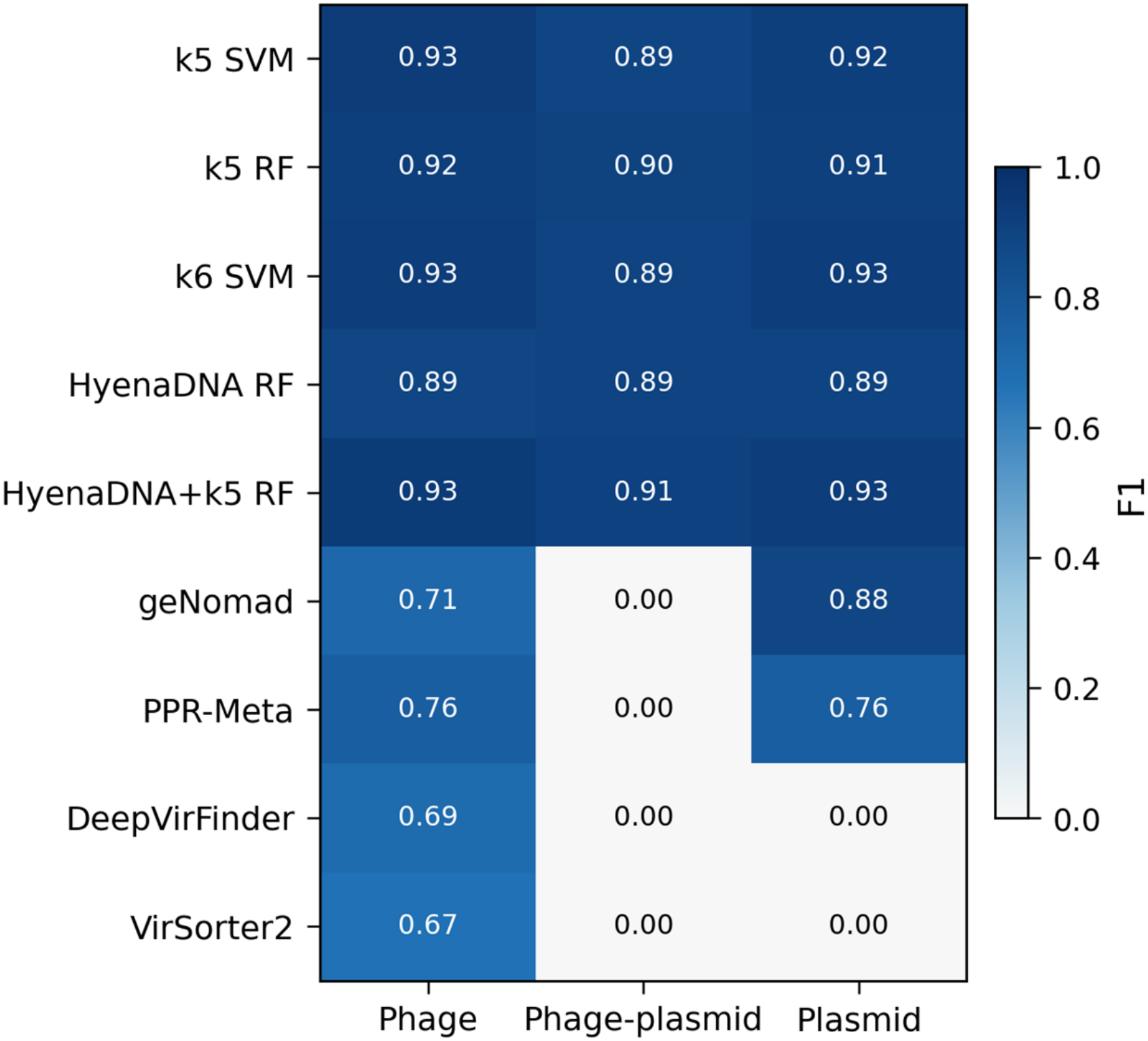
Per-class F1 for triMGE and for four external tools. Rows are models and columns are the true classes phage, phage-plasmid, and plasmid. The number in each cell is the F1 score. The color scale runs from 0 (white) to 1 (dark blue). The five triMGE rows are scored on the matched test set (n = 638). geNomad and PPR-Meta are scored on the full benchmark of 4,248 sequences. DeepVirFinder and VirSorter2 are scored on the sequences each tool returned. A phage-plasmid F1 of 0 means the tool has no phage-plasmid label, so every true phage-plasmid is an error under the strict score. DeepVirFinder and VirSorter2 also have a plasmid F1 of 0 because their outputs were evaluated as viral detectors, without a plasmid label. SVM, support vector machine; RF, random forest; k5 and k6, 5-mer and 6-mer frequencies.

**S3 Fig.**
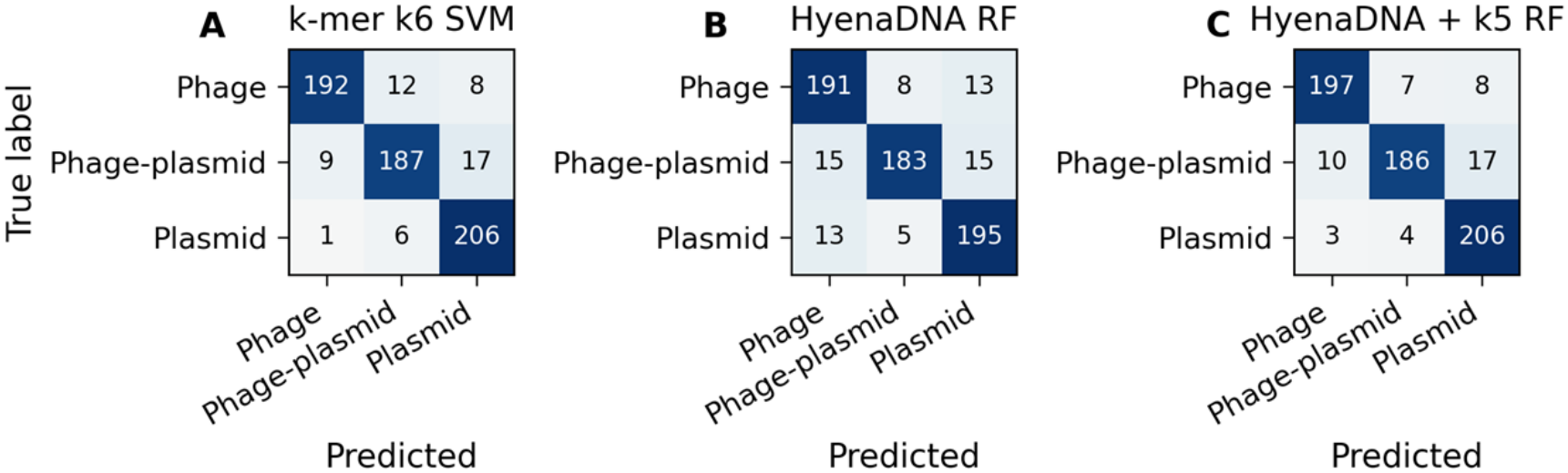
Three-class confusion matrices for the best model of each feature set. Counts are sequences in the stratified test set (n = 638). Rows are the true label and columns are the predicted label. The color darkens with the count. (A) Support vector machine on 6-mer frequencies. (B) Random forest on the HyenaDNA embedding alone. (C) Random forest on the HyenaDNA embedding joined to 5-mer frequencies. SVM, support vector machine; RF, random forest.

**S4 Fig.**
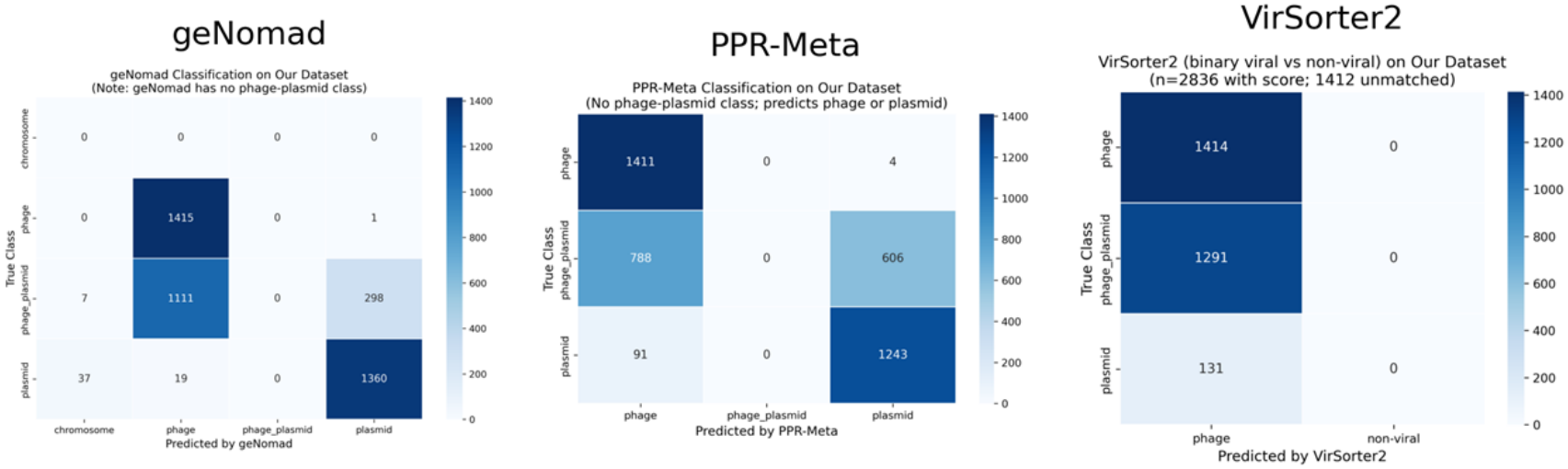
Confusion matrices for geNomad, PPR-Meta, and VirSorter2 on the full benchmark. Each panel counts sequences from the 4,248-sequence set. Rows are the curated label and columns are the label returned by the tool. The color darkens with the count. geNomad has no phage-plasmid class: virus calls are shown in the phage column, and the phage-plasmid column is empty. PPR-Meta likewise returns phage, plasmid, or chromosome and has an empty phage-plasmid column. VirSorter2 is scored as viral or non-viral on the 2,836 sequences that received a score. The other 1,412 sequences, mostly plasmids, are absent from that panel. Every scored sequence was called viral, so the non-viral column is empty.

**S5 Fig.**
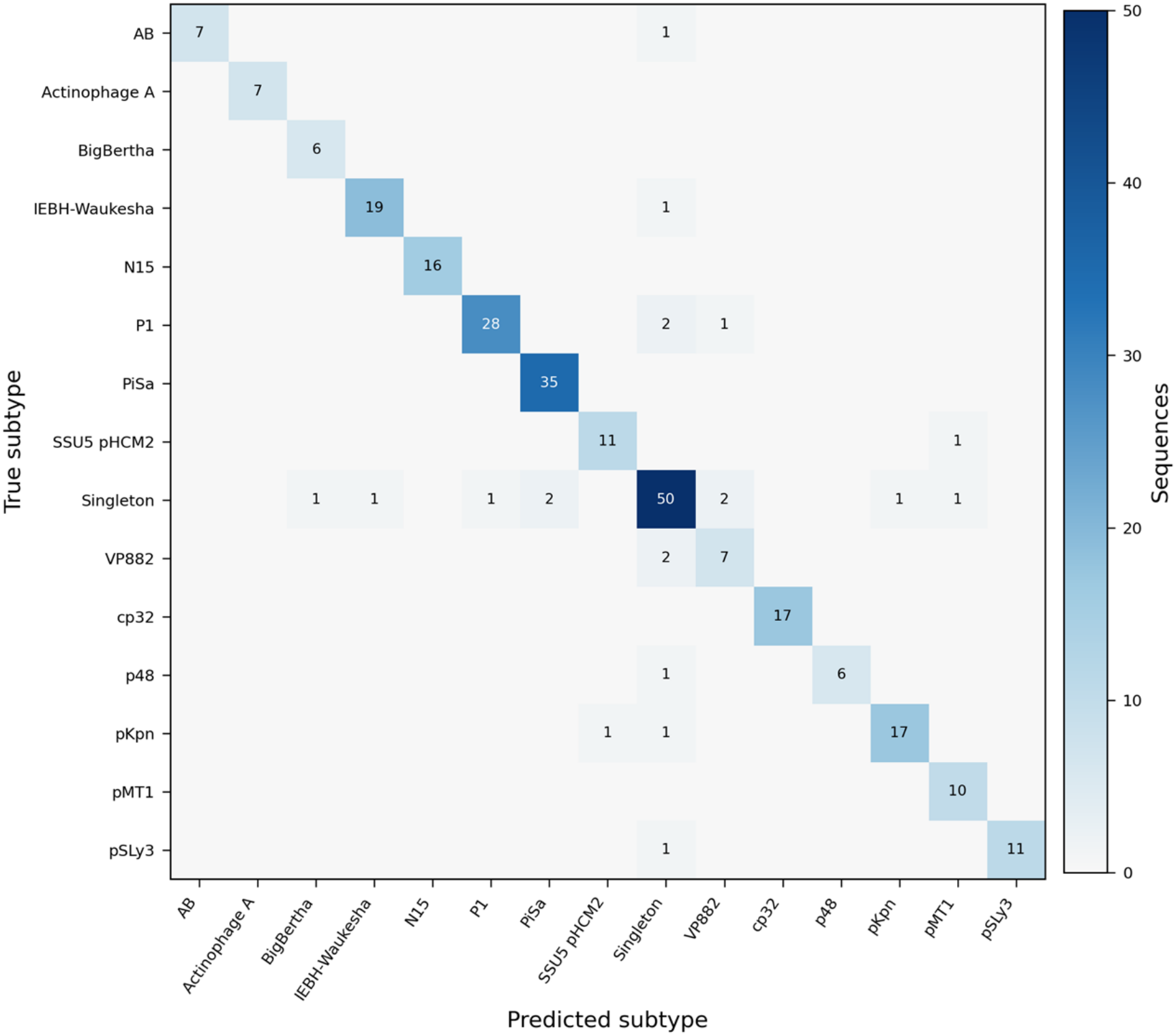
Confusion matrix for phage-plasmid subtype assignment. The matrix is the subtype test set (n = 268) for the 5-mer support vector machine, after mapped categories with fewer than 20 sequences were removed (1,336 sequences in 15 subtypes). Rows are the true catalogue subtype and columns are the predicted subtype, in alphabetical order. The number in a cell is the count of test sequences. Cells without a number are zero. The color scale encodes that count. Correct calls lie on the diagonal.

